# The novel role of lncRNAs in prediabetic patients from Durban, South Africa and their potential use as biomarkers in the pathophysiology and prognosis of prediabetes

**DOI:** 10.64898/2026.12.10.772829

**Authors:** Nomusa Christina Mzimela, Fave Yohanna Tata, Aubrey Mbulelo Sosibo, Phikelelani Siphosethu Ngubane, Andile Khathi

## Abstract

Prediabetes is a condition where the body has high blood glucose levels but not high enough for a diagnosis of type 2 diabetes (T2D). This condition often precedes the onset of T2D and said to arise from sedentary lifestyles and chronic consumption of high calorie diets. LncRNAs have been reported to be expressed in immune cells such as NTT, NRON and DC. City of Durban in South Africa has been reported to have high prevalence of pre-diabetes among population aged from 25 to 45 yrs. In this study, we sought to investigate the expression of selected lncRNAs in this population. Upon ethical approval, samples (n=46) were collected from King Edward hospital. Blood glycated haemoglobin and glucose levels were used to group them into 3 groups where non-diabetic (n=9), pre-diabetic (n=15) and T2D (N=22). LncRNAs relative expression were measured using qPCR and data analysed using SPSS statistics v28. There results showed a statistically significant (p<0.05) increase in lncRNA-NRON, an increase in lncRNA-DC and a decrease in expression of lncRNA-NTT expression in the PD group by comparison with ND group. Expression of lncRNAs reported during the immune response paves the way for exploration of immunity at a genetic level using immune cells.

## INTRODUCTION

The prediabetic state is occurs when blood glucose levels are higher than normal but not high enough for a diagnosis of type 2 diabetes mellitus (T2DM). Prediabetes is characterised by impaired fasting blood glucose (FBG): 5.6 -7.0 mmol/L, elevated 2 h postprandial blood glucose (2 h - OGTT): 7.8 -11.0mmol/L and increased glycated haemoglobin levels (HbA1c): 5.7-6.4% [1]. Prediabetes often precedes the onset of T2DM and there have been studies that show that the complications associated with T2DM begin during the prediabetic state [1,2]. Prediabetes often precedes the onset of T2DM and there have been studies that show that the complications associated with T2DM begin during the prediabetic state is considered a risk factor for developing type 2 diabetes is on the increase, remains neglected and unnoticeable. Some of the complications reported in T2D are dysregulated immune function and chronic inflammation [3–5]. In a diet-induced animal model of prediabetes, it has been similarly shown that prediabetes is associated with immune activation and chronic inflammation [6,7]. This indicates that early detection of prediabetes accompanied by timely interventions could significantly decrease the risk of progression to T2DM and the associated complications.

However, the expression of long non-coding RNAs (lncRNA) that are invariably involved in immune response, immune cell development and inflammatory pathways has never been explored for diagnosis of prediabetes and taming the risk of developing type 2 diabetes and other related conditions. The long non-coding RNAs (lncRNA) are RNA molecules that are characterised by more than 200 nucleotides that also lack protein transcription capacity [8,9]. They are present in extracellular fluids such as serum, plasma, and urine. According to Jain and colleagues, in normal endocrine physiology and development, the lncRNAs have been implicated to play important roles such as several lncRNAs are reported to be highly expressed upon addition of glucose on culture of β-cell, lncRNA-HI-LNC25 playing role in insulin regulation and lncRNA ANRIL regulating glucose homeostasis in diabetes [10]. Additionally, lncRNAs have been reported to be indispensable during the immune cell’s development and immune response regulation [10,11]. Interestingly, lncRNAs have been reported to be involved in the inflammatory signalling pathways that involve the pathways such as NF-_k_B, p38/MAPK, and JAK/STAT [12–16]. Reports have detected that the human genome has about 27, 919 lncRNAs and about 70 % of these lncRNAs are reported to be functional [17]. LncRNAs such as Non-coding transcript in T-cells (NTT), Non-coding Repressor of nuclear factor activated T-cells (NRON) and Non-coding RNA expressed in dendric cells (DC) have been reported to play a role in T2D, immunity and inflammation [10,18]. In T2D, LncRNA-DC has been reported to be one of the lncRNA responsible for the differentiation of human monocytes to dendric cells by promoting STAT3 phosphorylation and activation [12,16]. Furthermore, lncRNA-DC has been reported to block domain-containing phosphatase-1 (SHP1) dephosphorylation during human monocyte differentiation to dendric cells [12,16]. LncRNA-NRON and lncRNA-NTT are the two RNAs that are representing the earliest genes that were identified in immune cells and are expressed in T-cells [19]. LncRNA-NTT is mainly expressed by human CD4^+^ T-cells when they are activated [19]. However, lncRNA-NRON has been reported to be a Ca^2+^ - activated transcription factor, a regulator of the nuclear factor of activated T-cells (NFAT) and also responsible for IL-2 expression in activated T-cells [19]. While these lncRNAs have been reported to play a role in several mechanisms of T2DM, their role in the prediabetic state is yet to be explored. Therefore, this study will explore the expression of selected lncRNAs (DC, NTT, and NRON) during the prediabetic state. According to Sosibo and colleagues, the eThekwini district in Durban, South Africa is categorised as one of the places with increasing prevalence of pre-diabetes [2,20]. The multi-ethnic population of this area is exposed to multifarious aspects that can lead to the development of prediabetes [21,22]. Therefore, using this population, this study sought to explore the selected lncRNAs (DC, NTT and NRON) expression at during the prediabetic state.

## METHODS

The study was carried out using laboratory equipment at the University of KwaZulu Natal, in Durban (South Africa) laboratories. A quantitative cross-sectional analytical study has been carried out with using human (n= 46) blood samples that had been collected from King Edward clinic upon approval through UKZN Biomedical Research Ethics Committee. From February 2021 to December 2022, the blood samples were collected from patients from all ethnicities who are of ages from 25 to 45 years. Selection of samples was according to selection criteria and data provided by hospitals mentioned upon signed informed consent.

### Ethics Approval

Before the collection of samples from hospitals mentioned above, we obtained the ethics approval from the Biomedical Research Ethics Committee (BREC) of the College of Health Sciences, the University of KwaZulu Natal (BREC REF NO: BE266/2019).

### Inclusion and exclusion criteria

This study worked with stored blood samples for normal, pre-diabetic and T2D patients with the subsequent inclusion and exclusion criteria as follows.

#### The sampling exclusion criteria

Any samples of patients that were below the age of 25 years and above 45 years. Blood samples of patients displaying other diseases either than T2D and pre-diabetes. Samples of patients with no history of liver disease, thyroid disease, kidney disease, heart disease, depression, and HIV. Blood samples of patients that are not professional sport athletes. Blood samples of patients under the influence of alcohol and also pregnant females.

#### The sampling inclusion criteria

Any blood sample of the patient that is non-prediabetic, pre-diabetic and type 2 diabetic upon screening. Blood samples of patients that are between the age of 25 years and 45 years, all genders, and all races.

### Pre-diabetes diagnosis criteria

To affirm whether or not samples have to be categorized as non-prediabetic, pre-diabetic or T2D, the American Diabetes Association (ADA) standards were applied. Additionally, from the facts received from the health facility for fasting glucose levels, HbA1c was measured using respective human ELISA kits from Elabscience, in line with the manufacturer’s instructions. The samples that confirmed HbA1c under 5.7% were considered non-prediabetic, while those between 5.7% and 6.4% were considered pre-diabetic. Samples with HbA1c levels above 6.4 % were considered as type 2 diabetic.

### Sample preparation and RNA extraction and purification

The blood samples of patients collected from King Edward Hospital were grouped into ND, PD and T2D groups. They were then centrifuged (Eppendorf centrifuge 5403, Germany) for 15 min at 3000 rpm to separate and collect plasma. The samples were subsequently refrigerated at − 80°C using bio-freezer (Snijders Scientific, Holland) prior to analysis. Pure Link RNA Mini Kit (Thermofisher scientific, Carlsband, USA) was used to extract and purify total RNA from plasma, as per manufactures instructions. To confirm the purity of RNA extracted, a nano drop (Thermofisher scientific, Carlsband, USA) was used and a range of an OD 260/280 ratio greater than 1.8 (>1.8) indicated pure RNA extracted. Extracted and purified RNA was then kept at − 80°C in bio-freezer (Snijders Scientific, Holland), for further analysis.

### Reverse Transcription of RNA into cDNA

The complementary DNA (cDNA) was synthesized from extracted RNA using the SuperScript III first-strand synthesis super mix (Thermofisher scientific, Carlsband, USA) for qRT-PCR following the protocol: Incubation of 50°C for 30 mins was set as a general starting point of a thermal cycler (Thermofisher scientific, Carlsband, USA). In a tube on ice to make 20 μL reaction mix, 2X RT Reaction mix, RT Enzyme mix, RNA and DEPC-treated water were used according to the manufacturer’s instructions. The tube with the mixture was incubated at 25°C for 10 minutes and was further incubated at 50°C for 30 minutes. The reaction was terminated at 85°C at 15 min and then chilled on ice. While chilled on ice, 1μL of *E. coli* RNAse H was added to a reaction and then incubated at 37°C for 20 minutes. The concentration and purity of the cDNA were measured per sample using nanodrop (Thermofisher scientific, Carlsband, USA) and stored at − 20°C for qPCR.

### Quantitative Real-Time Polymerase Chain Reaction(qRT-PCR) per LncRNA

Quantitative Real-Time qPCR (RT-qPCR) was used to assess the expression of selective lncRNAs (NRON, DC, and NTT). The complementary DNA (cDNA) obtained was standardized and normalized to a concentration of 400 ng/mL for the preparation of 10 μL qPCR reaction volume per well with TaqMan advanced master mix (2X) (Thermofisher scientific, Carlsband, USA), TaqMan Assay (20X) and nuclease-free water as per manufacturer’s protocol. RT-qPCR amplification and measurement were performed using the TaqMan pre-designed primers obtained from Thermofisher scientific, for NR0N *(Catalogue number: 4426961, Assay ID: Hs04274940),* NTT *(Catalogue number: 4331348, Assay ID: APGZNP3),* and DC *(Catalogue number: 4331348, Assay ID: APZTMK2)* on the BioRad CFX96 thermocycler in the following PCR conditions: hot start activation at 95 °C for 20 seconds (s), followed by 35 cycles of 3 s at 95 °C for denaturation and 30 s at 60 °C for annealing and extension. The expression of the lncRNAs were measured using GAPDH as an internal control for normalization. Gene expression was then analysed and presented as relative fold change compared to the control (2−ΔΔCt)

### Statistical analysis

Bio-Rad CFX Maestro 2.2 software version 5.2 to was used to analyse the relative expression of each target in the samples (ND, PD and T2D) and reference gene used in triplicate for all assays performed. Data were then analysed using SPSS statistics v28. The glucose, HbA1c and lncRNAs data of the groups were analysed and compared by applying One way ANOVA and Tukey’s post hoc test using SPSS v28. Data expressed as means ± standard error of means (±SEM). Values of p <0.05 indicate statistical significance.

## RESULTS

The study had a total of 46 participants that were divided into 3 groups; 9 in non-diabetic (ND), 15 pre-diabetic (PD) and 22 type 2 diabetics (T2D). This study had ND group with 6 females and 3 males, PD group (PD) with 11 females and 4 males and T2D group had 16 females and 6 males (see figure1).

### Blood glucose and glycated haemoglobin levels

Levels of glucose and glycated haemoglobin were measured in the blood in all the three experimental groups. The results showed an increase in fasting glucose levels in T2D group by comparing it to the ND group (see figure 2a). The results also showed an increase in fasting glucose levels in the PD group by comparison to the fasting glucose levels of the ND group (see figure 2a). The results showed an increase in glycated haemoglobin levels in T2D group by comparing it to the ND group (see figure 2b). There was also an increase in glycated haemoglobin in the T2D group by comparison to the PD group (see figure 2b). All groups were within the ranges outlined by ADA guidelines.

**Figure 1:**
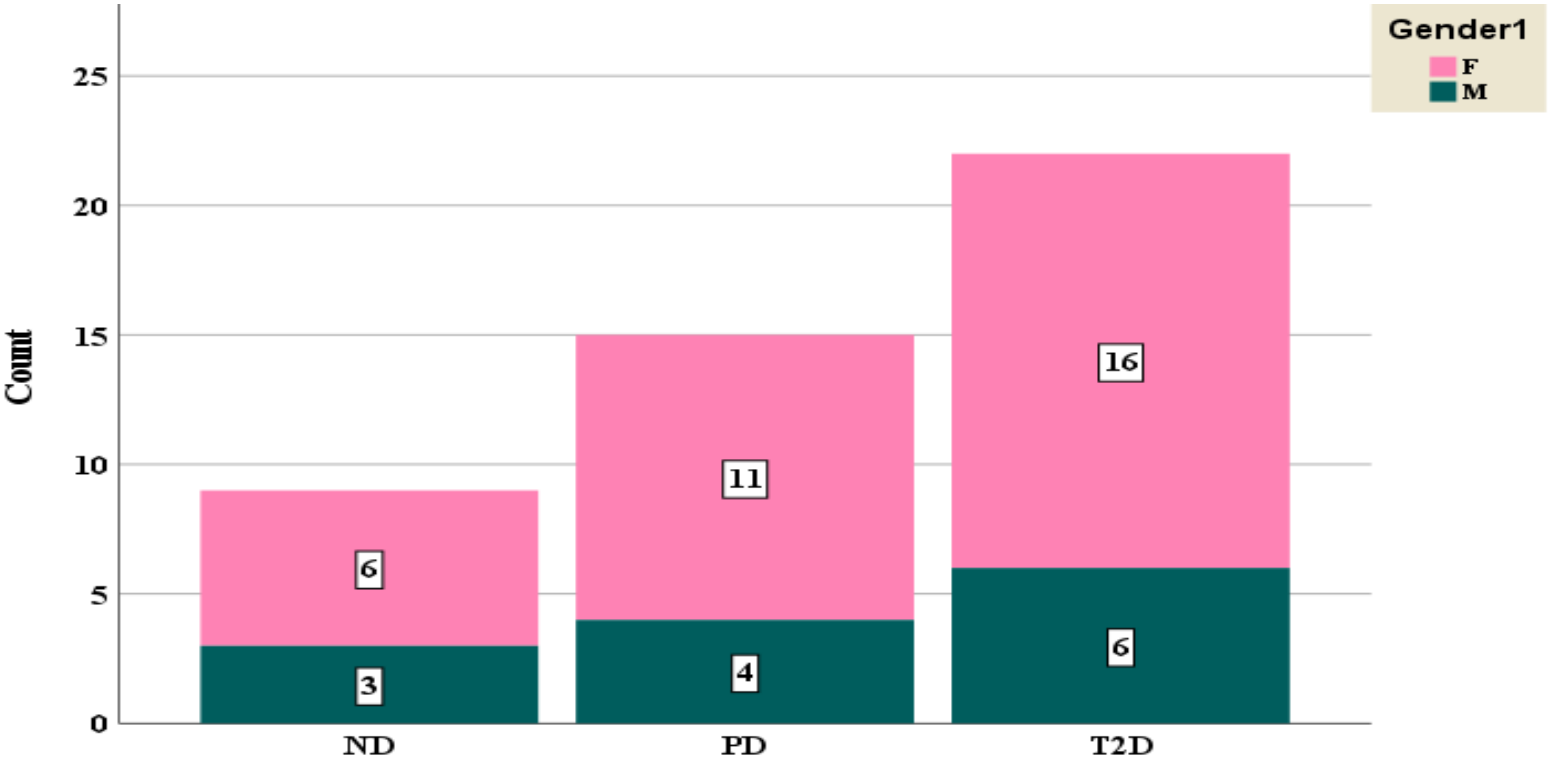
Graph showing the gender count of males and females per group (ND, PD and T2D)

**Figure 2:**
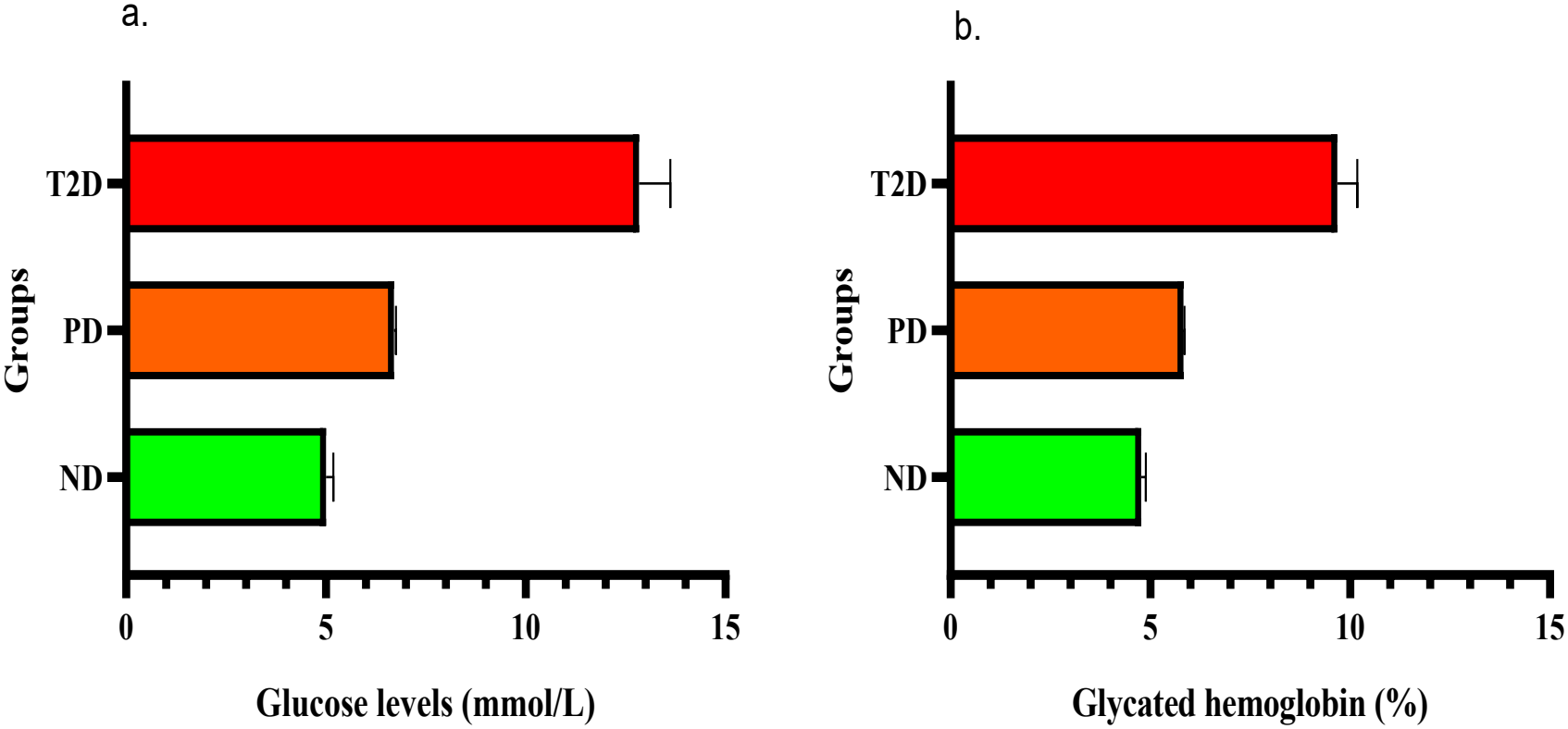
Graph showing the fasting glucose levels and glycated haemoglobin percentage of all 3 groups (ND, PD and T2D). Data presented in ± SEM.

### Relative expression of lncRNA-NRON

The relative expression of lncRNA-NRON was measured in all experimental groups. The results showed a significant increase in the expression of lncRNA-NRON in the PD group by comparison to the expression observed in ND group (see figure 3). However, the expression of lncRNA-NRON observed in PD group was significantly lower by comparison to the T2D group (see figure 3).

**Figure 3:**
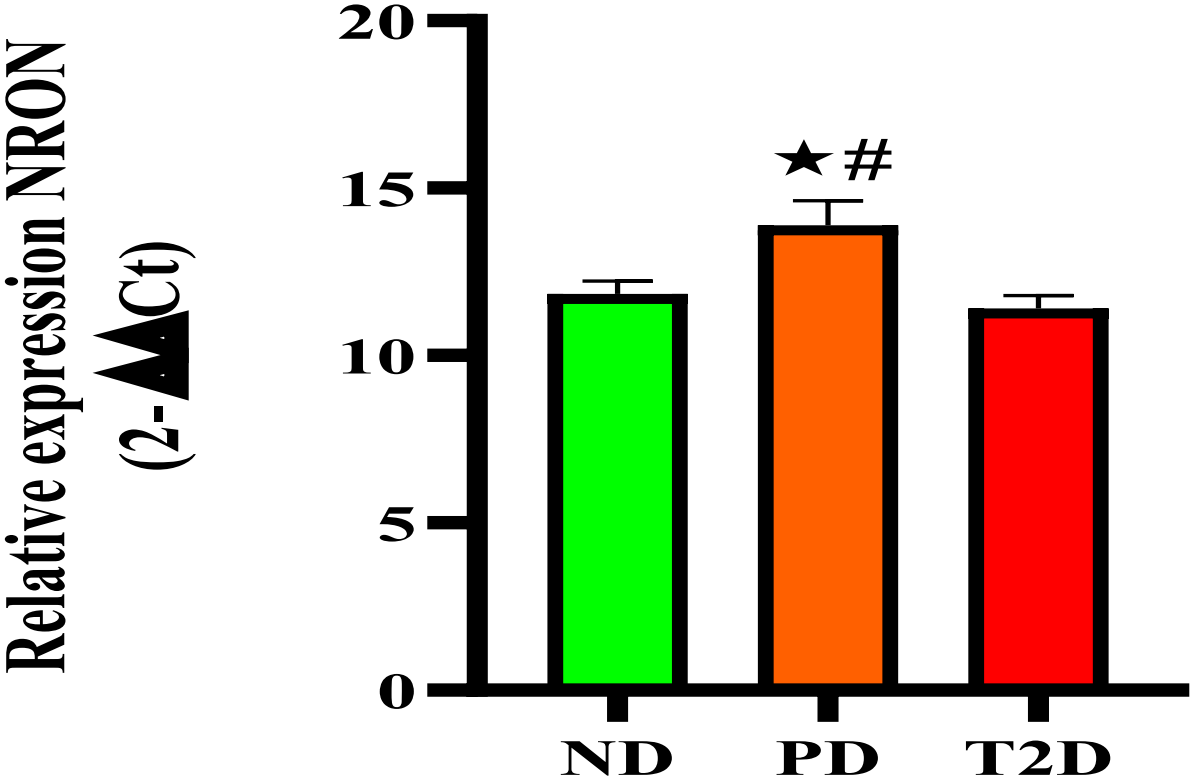
Graph showing relative expression of lncRNA-NRON of 3 groups (ND, PD and T2D), where * represent significance between ND and PD (p< 0.05) and # represent significance between PD and T2D (p< 0.05). Data presented in ± SEM.

### Relative expression of lncRNA-NTT

The relative expression of lncRNA-NTT was measured in all experimental groups. The results showed a decrease in the expression of lncRNA-NTT in the PD group by comparison to the expression observed in the ND group (see figure 4). However, the expression of lncRNA-NTT observed in PD group was significantly higher by comparison to the T2D group (see figure 4).

**Figure 4:**
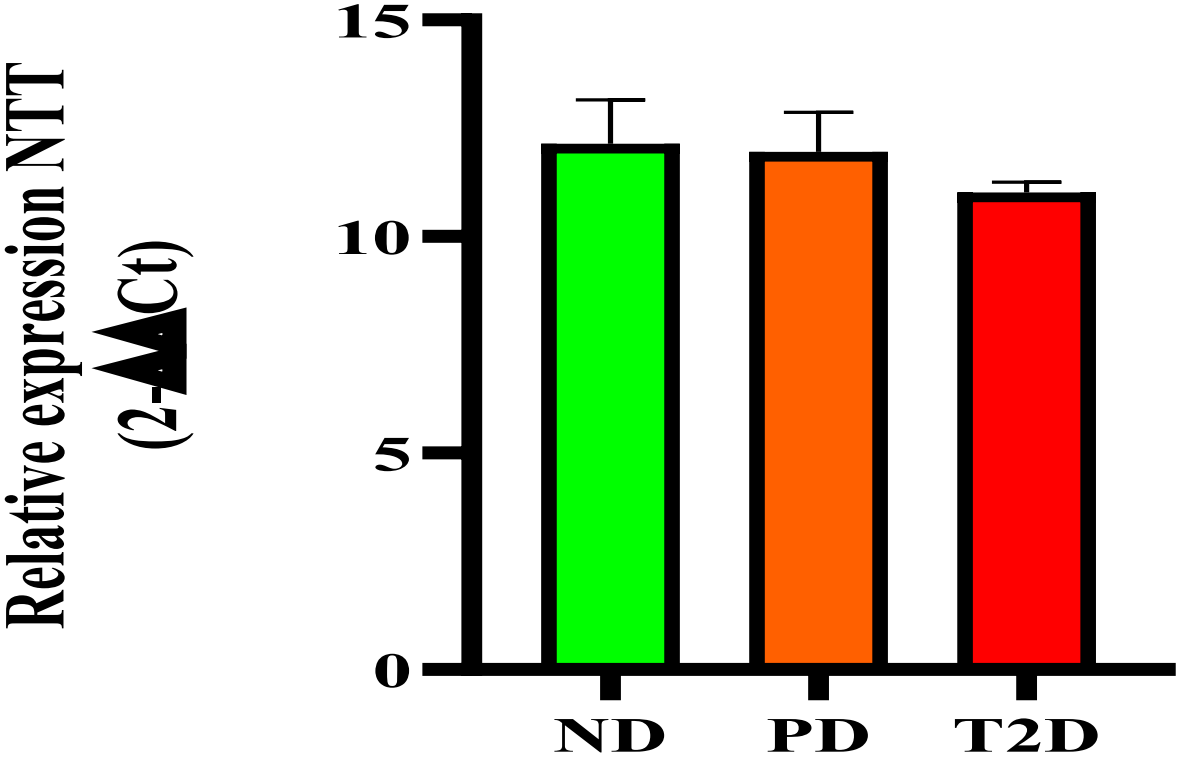
Graph showing relative expression of lncRNA-NTT ND, PD and T2D groups. Data presented in ±SEM.

### Relative expression of lncRNA-DC

The relative expression of LncRNA-DC expression was measured in all experimental groups. The results showed an increase in the expression of lncRNA-DC in PD group by comparison to the expression observed in the ND group (see figure 5). However, the expression of lncRNA-DC expression observed in PD group was lower by comparison to the T2D group (see figure 5).

**Figure 5:**
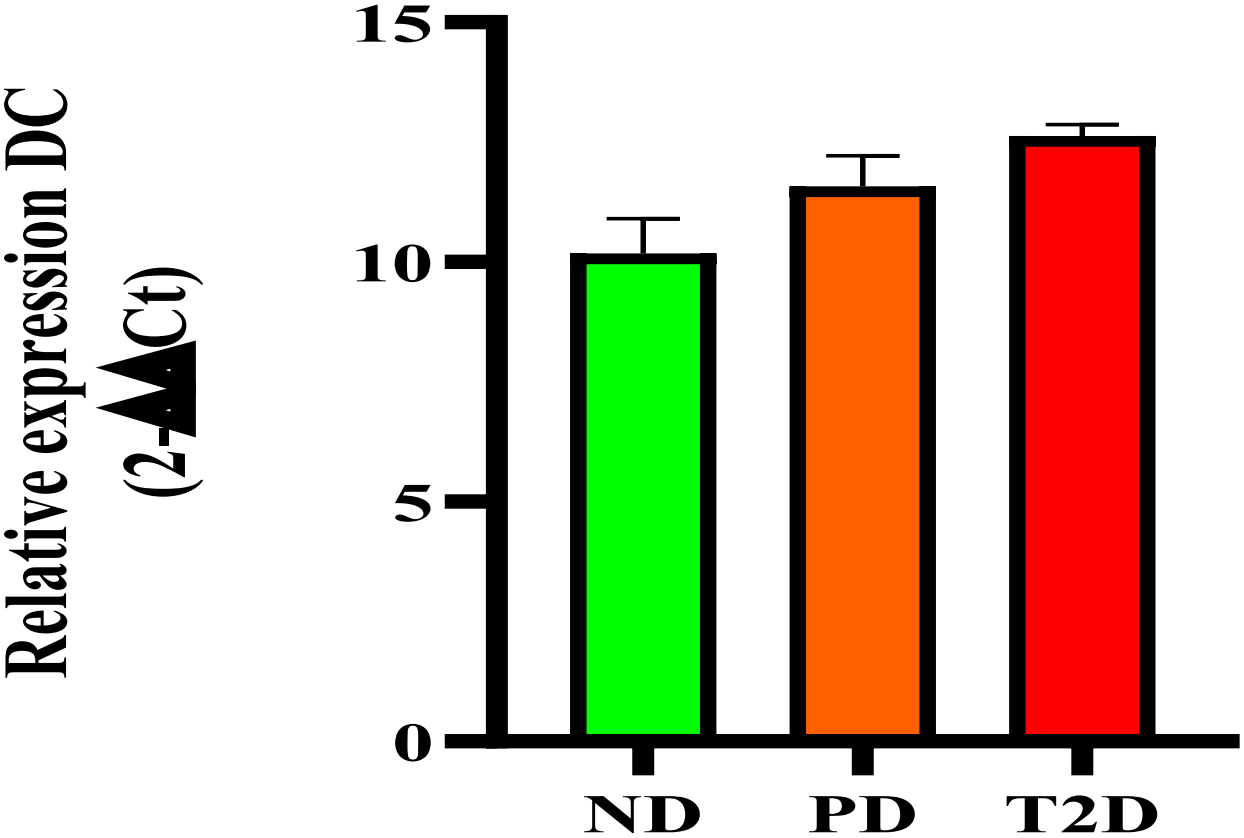
Graph showing relative expression of lncRNA-DC of 3 groups (ND, PD and T2D). Data presented in ±SEM.

## DISCUSSION

Recent evidence shows that lncRNAs play a vital role in directing the improvement of numerous immune cells and controlling the dynamic transcriptional applications which are a hallmark of immune cell activation [13,23,24]. LncRNA-DC, lncRNA-NTT and lncRNA-NRON have been reported to be involved in T2D, inflammation and immunity[10,18,24]. However, the onset of T2D is often preceded by pre-diabetes, where the blood glucose levels are above normal homeostatic range but below the level of a T2D diagnosis [25]. The state of these three lncRNAs has never been explored even at pre-diabetes stage. The city of Durban in South Africa has a multi-ethic, biodiverse population where the prevalence of prediabetes has been shown to be on the rise, specifically in the age range of 25-45 years [21,22]. Using this population, this study discusses the expression of these three lncRNAs in patients that are non-diabetic, prediabetic and type 2 diabetic to assess any their possible role in activation of immune cells during pre-diabetes.

According to Lau and colleagues, T2D patients have an extended quantity of senescent T cells in each of the CD4^+^ and CD8^+^ T cell compartments which is causative for the development and progression of T2D [26]. Additionally, senescent T-cells have been reported to be a proinflammatory subset that is secreting their precise array of proinflammatory products upon activation [26]. A multiplied presence of senescent T cells has an unfavourable effect on immune function throughout T2D stage [26]. CD4^+^ helper T cells also play a critical role in a series of T2D associated complications [27]. Upon activation, naïve T cells go through transcriptional and epigenetic adjustments as they proliferate and differentiate into specific effector subsets which include the production of interleukin-2 (IL-2)[28,29]. This produced IL-2 has been reported to promote naïve T cell proliferation and survival [28,30]. Additionally, IL-2 production requires the NFAT1 transcription, activating protein-1(AP-1) and nuclear factor kappa B (NF-κB) [11,28,31]. Remarkably, the function of NFAT1 that is required in T cell activation is regulated by the lncRNA-NRON [28]. One of the lncRNA discovered on T-cells is phosphorylated in resting T-cells called lncRNA-NRON [23,32]. LncRNA-NRON is a non-coding transcription repressor of NFAT (Nuclear Factor of Activated T cells) [29]. This function of lncRNA-NRON is achieved by inhibiting nucleocytoplasmic shuttling of NFAT [29]. It is this function of lncRNA-NRON that permits it to be labelled as a transcription regulator for the immune system at some point of immune response [29]. According to Mowel and colleagues, lncRNA-NRON facilitates the scaffold of the interaction of NFAT1 with GTPase activating protein (IQGAP) and three inhibitory NFAT1 kinases CKe, GSKb, and DYRK which results in translocation of NFAT1 from the cytoplasm to the nucleus [28]. IQGAP1-NRON interaction causes an increase in NFAT dephosphorylation and nuclear translocation [32]. This results in inflammation and the release of certain cytokines such as IFN-γ [28].

T2D is characterised by chronic hyperglycaemia which exacerbates chronic inflammation and the release of cytokines for inflammation [33]. From the results obtained in this study we observed an increase in fasting glucose levels and glycated haemoglobin levels in PD group by comparison with ND group. Furthermore, there was a further increase in fasting glucose levels and glycated haemoglobin levels in T2D group by comparison with ND group. These observations suggest that there is a hyperglycaemic condition at PD stage, and it exacerbate to contribute to the onset of T2D. Additionally, this chronic hyperglycaemia has been reported to cause chronic inflammation resulting in cytokine storm which is in line with the results obtained.

However, in the prediabetic state, hyperglycaemia is acute [34]. Inflammation is also acute as the produced T-cells are still reacting to the toxic effect of hyperglycaemia caused by insulin resistance. It is indeed seconded by the results of the study on PD group in comparison with ND group where there was a significant increase in the expression of lncRNA-NRON in the PD group. By further looking at the results obtained, we also observed that the expression of lncRNA-NRON in PD group was significantly higher in comparison with the T2D group. From the results we can suggest that there was acute hyperglycaemia in the prediabetic state that caused more production of T-cells from bone marrow. As these T-cell are release to circulation they were exposed to the toxic effect of hyperglycaemia which then activate them, resulting in increased levels of lncRNA-NRON in circulation. However, during T2D, it has been reported that hyperglycaemia is chronic and inflammation which the lead to suggestion that the activation of T-cells is neutral as the abnormalities are now chronic as shown by our T2D group.

Another non-coding transcript in T-cells, specifically CD4^+^ T cells, is lncRNA-NTT [35]. CD4^+^ T-cells have been reported to be increased in the visceral adipose tissue of obese and T2D subjects, which indicates adipose tissue inflammation [36]. Additionally, CD4^+^ T cells have been reported to function in controlling immune-adipose tissue crosstalk during the progression of T2D [36]. LncRNA-NTT is a lncRNA located at chromosome 6q23-q24 and has been reported to have a close relationship to *IFNGR1, TNFAIP2, PBOV1 and MYB* genes that are involved in proliferation, immunity and haematopoiesis [32]. Additionally, Liu and co-workers reported that lncRNA-NTT is located adjacent to both the the IFNγ (12q15) and IFNγ Receptor (6q23) encoding gene [37]. It is a 17-kb long non-coding transcript that is polyadenylated, unspliced and localised in the nucleus [19,37]. LncRNA-NTT transcripts are only found only in activated CD4^+^T-cells and have not been found on resting CD4^+^T-cells [37]. An experiment by Liu and co-workers indicated that the induction functions of lncRNA-NTT are altered upon activation of T-cells [37]. Its’ function is to regulate the expression of IFN-γR [37]. However, further evidence needs to be collected based on the function of NTT. According to Liu and co-workers, inflammatory profiles produced by CD4^+^ T cells, define human prediabetes as a unique inflammatory state as prediabetes produces a unique cytokine profile when compare with non-diabetic and T2D human subjects[38]. Additionally, during immune response such as T2D caused by hyperglycaemia, T-cells are produced and the cells such as CD4^+^ are recruited to the inflamed area where they undergo inflammation by secreting inflammatory cytokines. The results showed a decrease in lncRNA-NTT expression in the T2D group by comparison with the ND group. These results suggest that at T2D stage, the activation of T-cells become neutral due to chronic hyperglycaemic condition and chronic inflammation. The toxic effect of hyperglycaemia is more chronic to cause more T-cells to trigger the expression of lncRNA-NTT, which is contributing to suppression of immune system reported in T2D.

In our results, we observed a decrease in lncRNA-NTT expression in the PD group by comparison with the ND group. Additionally, when comparing expression of lncRNA-NTT of PD with T2D, there was a higher expression of lncRNA-NTT in the PD group. This indeed suggests that there is inflammation during the progression of the PD to T2D. We postulate that the activated CD4^+^ T-cells are recruited to an inflamed area therefore causing a decrease in T-cells in circulation. This recruitment also has an effect on the expression of lncRNA-NTT expression in circulating CD4^+^ T-cells because the recruitment of cells to an inflamed area decreases them from circulation. Further studies are needed to confirm this by measuring the concentration of IFN-γ in these groups.

Macrophage activation is stricken by T cells and those T cells play a dominant function in maintaining inflammatory methods and insulin resistance by inducing proinflammatory cytokines in metabolic organs [27]. However, monocytes have been reported to be the central players in orchestrating complex immune responses [39]. Monocytes have been reported to further differentiate into macrophages and dendric cells(DCs) [39]. DCs have been reported to be cells that link innate immunity with adaptive immunity [40]. They play a role in shaping the immune response by presenting antigens and stimulating naïve T-cells [41–43]. Interestingly, conversional DC for skin and blood has been reported to exclusively express lncRNA-DC upon activation [43,44]. Additionally, this lncRNA-DC is required for the differentiation of monocytes to DCs [45]. LncRNA-DC is reported to be essential for the activation of T-cells and the uptake antigen [43]. LncRNA-DC directly binds with STAT3, which then prevents the dephosphorylation of transcription factor STAT3 by domain-containing phosphatase 1(SHP1)[43,46]. This binding therefore activates STAT3-dependent transcription [43]. Upon activation, STAT3 mediates the transcription of genes encoding for DC differentiation [43]. This activation, therefore, promotes the differentiation of monocytes to conventional dendritic cells and the production of certain cytokines, such as IL-12 [30,45]. Furthermore, reports have indicated that JAK/STAT pathway is a crucial pathway for cell growth, development of cells, differentiation of cells and immune cells survival [47]. A study by Alikhah and colleagues reported an increase in lncRNA-DC in T2D subjects [16]. They further mentioned the effect of hormones in increasing lncRNA-DC on women such as one potential estrogen receptor-binding site in lncRNA-DC promoter [16]. However, further investigation is required for the oestrogen-binding site in the lncRNA-DC promoter. Indeed, our results showed an increase in lncRNA-DC expression in the T2D group which is in line with a report by Alikhah and colleagues. From the results obtained, it can be suggested that hyperglycaemia reported in T2D induces the differentiation of monocytes to macrophages and DCs thereby causing expression of lncRNA-DC on activated DCs. The results of our study showed an increase in lncRNA-DC expression in the PD group by comparison to the ND group. This suggests that there is upregulation of inflammatory pathways and that the moderate hyperglycaemia seen in prediabetes exacerbates the activation of differentiated DC cells. Additionally, since inflammation involves cytokines such as IL-6 and interferons type I(IFN-I), they have also been reported to activate the JAK/STAT3 signalling pathway which also causes more activation of the DCs and further expression of lncRNA-DC [48]. IL-6 and its ligand has been reported to be able to effectively activate STAT and the target gene of NF-κB has been shown to encode IL-6 [48]. This then suggests that STAT3 may play a role in the activation of the NF-κB pathway which further exacerbate inflammation resulting in chronic inflammation and more expression of lncRNA-DC [48]. This worsening of inflammation could further contribute to progression of pre-diabetes to T2D.

## CONCLUSION

The involvement of long noncoding RNAs during the immune response paves the way for the exploration of immunity on a genetic level using immune cells. The results obtained in this study gave pivotal insights into the expression of these lncRNAs during the pre-diabetes state. Further investigation would be very useful as this activation involve certain cells such as macrophages and dendric cells which have not yet been measured at pre-diabetic stage and also the measurement of other inflammatory cytokines such as IL-2 and type I interferons. In addition to these 3 RNAs (NRON, NTT and DC), more lncRNAs can be explored. The expression of the RNAs during pre-diabetes stage could potentially be used to detect the progression of pre-diabetes towards T2D. Additionally, it would also be of great interest to explore how these lncRNAs can be manipulated to control disease progression at a genetic level.

### Recommendations

Further investigation on the expression of the cytokines such as IL-12 and IFNγ in the pre-diabetic state. We also recommend exploring the pathways such as NF-_k_B, p38/MAPK, and JAK/STAT. It can also be recommended to explore other lncRNAs in the pre-diabetic state such as NEAT1, NeST, H19 and MALAT1.

### Limitations

Due to budget constraints, we could not measure all the cytokines involved and pathways mentioned. The concentration of the cells that express these lncRNAs were not measured.

## Acknowledgments

The authors would like to express gratitude to Mr Dennis Makhubela for the technical expertise. The authors are grateful to King Edward hospital for the samples used for the study as well as the National Research Foundation for providing funding (South Africa).

## Declaration of interest statement

### Ethics Approval

The ethics approval was obtained from the Biomedical Research Ethics Committee (BREC) of the College of Health Sciences, the University of KwaZulu Natal (BREC REF NO: BE266/2019)

### Availability of Data and Materials

The datasets used and/or analysed during the current study are available from the corresponding author on reasonable request.

